# Generation and Validation of a Conditional *Tead3* Mouse Model

**DOI:** 10.64898/2026.11.30.769550

**Authors:** Xiaohui Guan, Min Hu, Xiangqin He, Juanjuan Zhao, Kunzhe Dong, Guoqing Hu, Jiliang Zhou

**Author notes:** **Corresponding author: Jiliang Zhou, M.D./Ph.D.**, Department of Pharmacology, Toxicology & Neuroscience Louisiana State University Health Shreveport, 1501 Kings Highway, Shreveport, LA 71103.

## Abstract

The TEA domain (TEAD) transcription factors are key downstream effectors of Hippo-YAP/TAZ signaling and play essential roles in organogenesis, tissue growth, and cardiovascular development. The mammalian TEAD family comprises four transcription factors (TEAD1-TEAD4), all of which recognize a common core consensus DNA sequence. Although TEAD1 has been extensively studied, the *in vivo* functions of other TEAD family members, particularly TEAD3, remain poorly understood. This knowledge gap persists despite substantial structural conservation among TEAD family members, overlapping expression patterns, and evidence of context-dependent functional redundancy. To facilitate the investigation of TEAD3 function *in vivo*, we generated and characterized a conditional *Tead3* floxed mouse allele that enables tissue-specific and temporally controlled deletion of *Tead3*. Crossing these mice with mice ubiquitously expressing Cre recombinase demonstrated efficient *in vivo* recombination of the floxed allele. In conclusion, the conditional *Tead3* floxed mouse model provides a valuable genetic tool for investigating the temporal and tissue-specific functions of TEAD3, as well as for elucidating functional redundancy and genetic interactions among TEAD family members in defined cell types using cell type-specific Cre drivers.

## Introduction

The Hippo signaling pathway is an evolutionarily conserved regulator of organ size, cell proliferation, mechanotransduction, and tissue homeostasis ^1^. In mammals, the core components of this pathway include the upstream kinases MST1/2 (mammalian STE20-like kinases 1 and 2) and LATS1/2 (large tumor suppressor kinases 1 and 2), the transcriptional coactivators YAP1 (Yes-associated protein 1) and TAZ (transcriptional coactivator with PDZ-binding motif), and the TEAD (TEA domain) family of transcription factors (TFs) ^2^. Upon inactivation of the upstream Hippo signaling pathway, YAP1 and TAZ translocate to the nucleus, where they interact with TEAD TFs to regulate the expression of target genes involved in cell proliferation, differentiation, and tissue homeostasis ^3^. Through their interactions with YAP1 and TAZ, TEAD proteins mediate major transcriptional outputs of Hippo signaling and contribute to embryonic development, organ growth, and tissue regeneration ^4^. Dysregulation of YAP1-TEAD signaling has been implicated in cardiac morphogenesis ^5^, vascular remodeling ^6^, and regulation of smooth muscle phenotype ^7,8^. Defining the individual contributions of TEAD family members is therefore essential for understanding the tissue-specific and context-dependent functions of Hippo signaling.

The mammalian TEAD family comprises four transcription factors (TFs): TEAD1 (also known as TEF-1), TEAD2 (ETF or TEF-4), TEAD3 (DTEF-1 or TEF-5), and TEAD4 (TEF-3 or RTEF-1) ^9^. All four TEAD proteins share a highly conserved TEA/ATTS DNA-binding domain and recognize the core consensus sequence 5′-GGAAT-3′. Genetic studies have established markedly distinct *in vivo* requirements among the four paralogs.

Global deletion of *Tead1* in mice causes early embryonic lethality, highlighting the essential role of TEAD1-mediated transcription during development ^10,11^. Moreover, cardiomyocyte- and smooth muscle-specific deletion of *Tead1* causes embryonic lethality due to severe defects in cardiovascular development ^12^. Inactivation of the *Tead2* gene in mice leads to defects in neural development with an increased risk for defects in neural tube closure ^13^. Although survived *Tead2*-null mice are overtly normal, combined deletion of *Tead1* and *Tead2* is embryonic lethal with mutants lacking characteristic structures such as a closed neural tube, notochord, and somites ^14^, demonstrating substantial redundancy between the two paralogs. *Tead2* and *Tead4* are the only two *Tead* genes expressed at significant levels in preimplantation mouse embryos. Inactivation of *Tead4* also results in a preimplantation lethal phenotype. However, disruption of *Tead4* after embryo implantation results in normal development, indicating that the requirement for TEAD4 is restricted to the trophectoderm lineage during preimplantation development ^15,16^. These findings indicate that dissecting TEAD function *in vivo* requires alleles that can be deleted in defined cell types and combined with one another, rather than additional constitutive single-gene nulls.

TEAD3 is the least characterized member of the TEAD family. Conditional alleles have been generated for *Tead1* ^11,17^*, Tead2* ^13^, and *Tead4* ^18^; however, no conditional allele has been reported for *Tead3*. This limitation has precluded investigations into its cell-type-specific functions and its potential functional redundancy with other TEAD family members. Here we generated and characterized a conditional *Tead3* (*Tead3* floxed allele) mouse line. We validated the targeted allele and demonstrated efficient Cre-mediated recombination *in vivo*, establishing a foundation for future studies investigating the cell type-specific functions of TEAD3 in development and tissue homeostasis.

## Results

### Expression of *TEAD* TFs in humans and mice

Prior to generating *Tead3* conditional allele mice, we examined the expression profiles of *TEAD1-4* across human and mouse tissues to characterize their tissue-specific expression patterns. Using GTEx V11 bulk RNA-seq data from human tissues (**Figure 1A**), we found that TEAD3 was the most abundantly expressed paralog in all three arterial tissues examined (thoracic aorta, coronary artery, and tibial artery) and in three visceral tissues (bladder, colon, and small intestine). In contrast, TEAD4, followed by TEAD1, was the most abundantly expressed TEAD family member in human skeletal muscle. All four TEAD members were expressed at relatively low levels in human heart, brain, liver, spleen, and kidney (**Figure 1A**).

**Figure 1.**
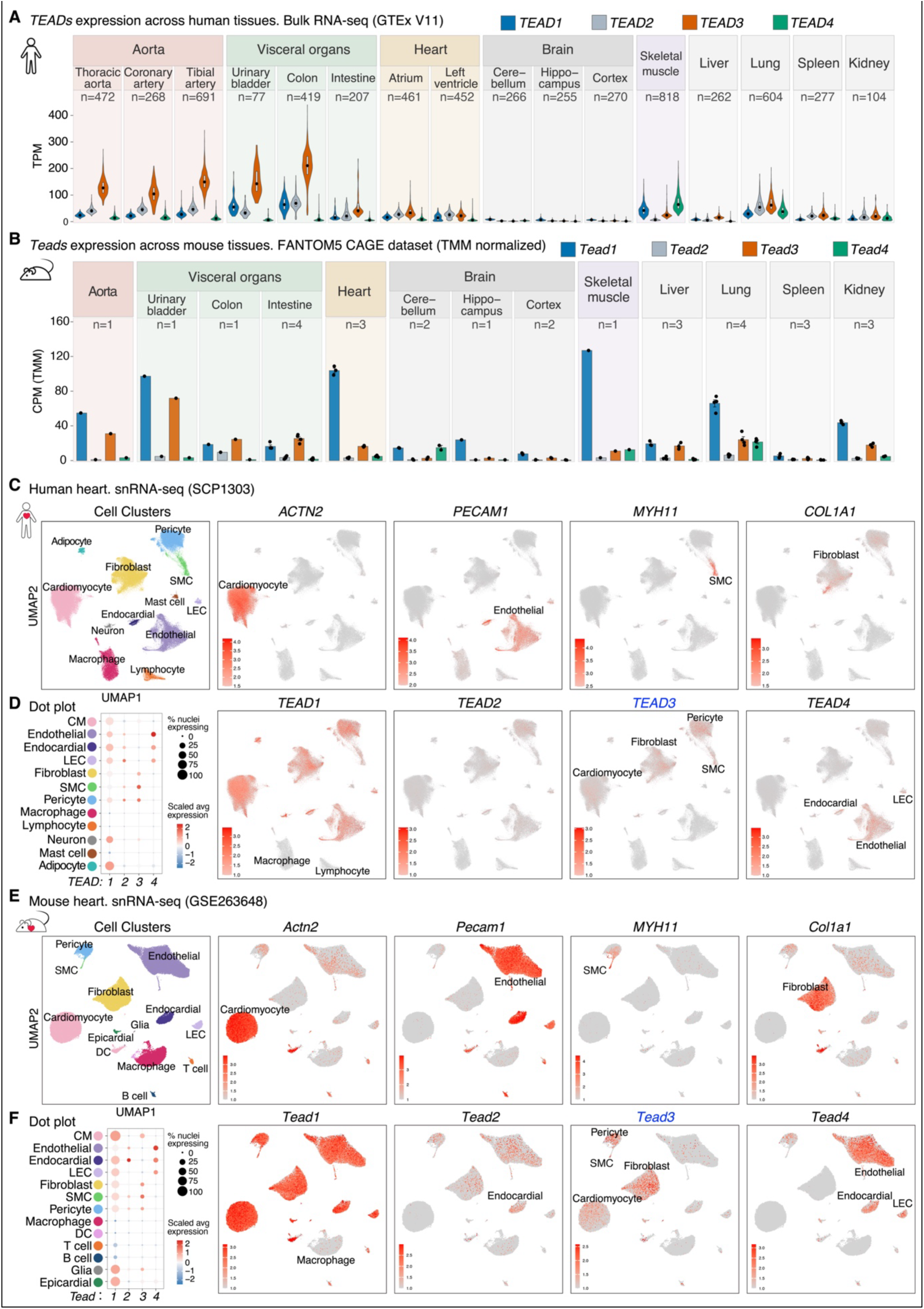
TEAD TFs expression in human and mouse tissues. **A.** Violin plots of *TEAD1-4* expression in selected human tissues from GTEx bulk RNA-seq data (V11). Expression is shown in transcripts per million (TPM), and sample sizes are indicated above each tissue. **B.** *Tead1-4* expression in corresponding mouse tissues from FANTOM5 cap analysis of gene expression (CAGE) data, shown as counts per million (CPM) after trimmed mean of M-values (TMM) normalization. **C-F.** UMAP embeddings of human (**C**, SCP1003) and mouse (**E**, GSE263648) cardiac snRNA-seq profiles. Cell clusters are color-coded according to their annotations. Feature plots show the expression of the indicated cell-type markers and *TEAD* paralog transcripts. *Tead* gene expression across different cell types in the adult human (**D**) and mouse heart (**F**) was further illustrated using dot plots. CM, cardiomyocyte. SMC, smooth muscle cell. LEC, lymphatic endothelial cell. DC, dendritic cell.

We next examined *Tead1-4* expression across mouse tissues using FANTOM5 CAGE data (**Figure 1B**). Unlike the expression pattern observed in humans, *Tead3* and *Tead1* were both highly expressed in the aorta and visceral organs, including the bladder, colon, and small intestine. Furthermore, *Tead1* was the most abundantly expressed paralog in several other mouse tissues, including the heart, skeletal muscle, lung, and kidney. *Tead2* and *Tead4* were generally expressed at lower levels, although *Tead4* exhibited appreciable mRNA expression in the brain cerebellum and lung (**Figure 1B**). Collectively, these data suggest that TEAD3 and TEAD1 are generally the more abundantly expressed TEAD paralogs across adult human and mouse tissues, whereas TEAD2 and TEAD4 exhibit comparatively lower mRNA expression levels.

Bulk tissue measurements cannot distinguish whether differences in TEAD paralog expression reflect tissue composition or cell-type-specific expression. Given the high expression of *Tead1* in the mouse heart (**Figure 1B**) and the reported embryonic cardiac defects in *Tead1*-null mice ^10,11^, we further investigated the cell-type-specific expression of TEAD family members using single-nucleus RNA-seq (snRNA-seq) datasets from human (SCP1303. Broad Single Cell Portal; **Figure 1C-D**) and mouse (GSE263648; **Figure 1E-F**; additional snRNA-seq datasets in **Supplemental Figure S1**) hearts. We used canonical marker genes to identify cardiomyocytes (ACTN2/*Actn2*), endothelial cells (PECAM1/*Pecam1*), smooth muscle cells (MYH11/*Myh11*), and fibroblasts (COL1A1/*Col1a1*). In human hearts, TEAD1 was broadly expressed across cardiomyocytes (CMs), endothelial cells (ECs), fibroblasts, smooth muscle cells (SMCs), and pericyte clusters. In contrast, TEAD3 exhibited a more restricted distribution at lower expression level, with enrichment in CMs, fibroblast, SMCs, and pericyte clusters, but not in ECs. TEAD4 expression was largely confined to the EC compartments including class EC, lymphatic EC and endocardial EC populations, whereas TEAD2 transcripts were sparsely detected across all cell types (**Figure 1C-D**). The expression pattern of *Tead1-4* in mouse heart exhibited a broadly comparable cell-type preferences as humans (**Figure 1E-F** and **Supplemental Figure S1 A-D**). Notably, none of the four TEAD family members exhibited detectable transcript expression in macrophages from either human or mouse hearts. Collectively, these bulk tissue and single-nucleus RNA-seq analyses demonstrate that TEAD paralogs exhibit distinct yet overlapping tissue- and cell-type-specific expression patterns.

### Generation of *Tead3* floxed allele mice

A targeted *Tead3* mutant mouse line, designated C57BL/6N-A^tm1Brd^ Tead3^tm1a(EUCOMM)Wtsi^/WtsiH (hereafter referred to as *Tead3^LacZ^* mice), was generated by the European Conditional Mouse Mutagenesis Program (EUCOMM) using embryonic stem (ES) cell clone EPD0453_5_B05 ^19,20^ (**Figure 2A**). The targeted allele contains a promoterless gene-trap cassette encoding β-galactosidase (LacZ), an En2 splice acceptor (SA), and an internal ribosome entry site (IRES), followed by a polyadenylation (pA) stop signal. This cassette is flanked by a Flp recombinase recognition target (FRT) site at the 5’ end and a loxP site at the 3’ end. The allele also contains a neomycin resistance selection cassette driven by the human β-actin promoter, with an FRT site at its 3’ end. Two loxP sites were engineered to flank exon 3 of *Tead3*. This design enables the generation of a conditional *Tead3* allele by crossing the targeted mice with Flp recombinase-expressing mice to remove the FRT-flanked gene-trap and neomycin resistance cassettes while retaining the loxP sites surrounding exon 3 (**Figure 2A**).

**Figure 2.**
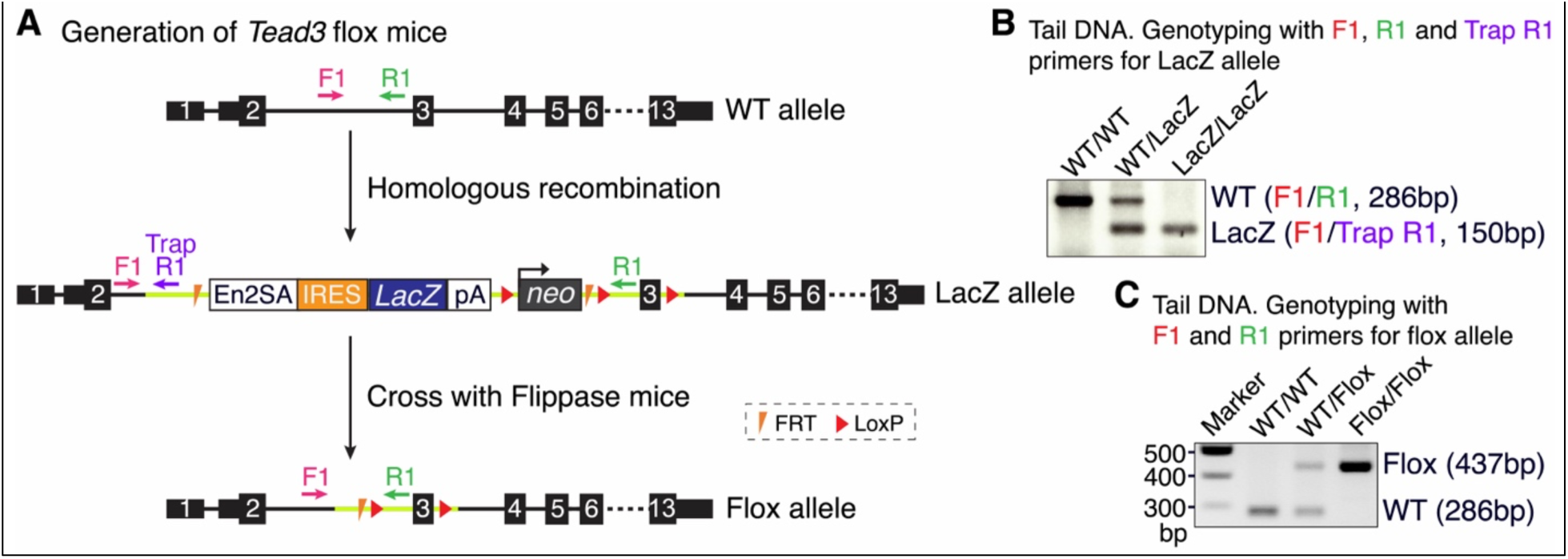
Generation of *Tead3* floxed mice. **A.** Schematic representation of the targeted *Tead3* allele generated by homologous recombination. Two FRT sites (orange downward arrowheads)-flanked En2SA/LacZ/neo cassette was inserted into the intron between exons 2 and 3 (E2 and E3) of the *Tead3* gene, and two loxP sites (red arrowheads) were positioned to flank E3 (not drawn to scale). The floxed allele was generated by crossing the targeted LacZ allele female mice with male FLP deleter mice to remove the En2SA/LacZ/neo cassette. Primers used for genotyping are indicated by color-coded arrows. En2SA, mouse En2 splice acceptor; IRES, internal ribosome entry site; LacZ, bacterial β-galactosidase gene; pA, polyadenylation signal; neo, neomycin resistance gene driven by the human β-actin promoter; FRT, FLP recognition target; loxP, locus of crossover in P1; F, forward primer; R, reverse primer. **B.** Representative agarose gel electrophoresis image showing PCR-based identification of the LacZ-containing targeted allele using tail genomic DNA and the F1, R1, and Trap R1 primers. **C.** Representative agarose gel electrophoresis image showing PCR-based identification of the floxed *Tead3* allele using tail genomic DNA and the F1 and R1 primers.

Crosses between heterozygous *Tead3^Lac/+^* mice and wild-type C57BL/6J mice yielded wild-type and heterozygous offspring at the expected Mendelian ratios. Genotyping and Sanger sequencing of genomic DNA isolated from the tails of adult offspring generated by intercrossing heterozygous *Tead3^Lac/+^* mice confirmed the targeted insertion of the *LacZ* gene-trap cassette into intron 2 of the *Tead3* locus in both heterozygous *Tead3^+/LacZ^* and homozygous *Tead3^LacZ/LacZ^* mice (**Figure 2B** and **Supplemental Figures S2-3**). Homozygous *Tead3^LacZ/LacZ^* mice generated by intercrossing heterozygous mice were viable, survived to adulthood, and exhibited no obvious phenotypic abnormalities (data not shown).

To generate the floxed *Tead3* allele (hereafter referred to as *Tead3^F^* mice), female *Tead1^LacZ/+^* mice were crossed with male mice carrying Flp recombinase in the germline to excise the FRT-flanked En2SA/IRES/LacZ/pA and neomycin resistance cassettes (**Figure 2A**). PCR analysis of genomic DNA isolated from adult mouse tails confirmed successful excision of these cassettes (**Figure 2C**). Sanger sequencing further verified the recombination junction and confirmed the generation of the conditional *Tead3* allele, in which loxP sites flank exon 3 (**Supplemental Figure S4**). The resulting *Tead3^F/+^* mice were subsequently intercrossed to generate homozygous *Tead3^F/F^* mice. Genotyping of adult offspring confirmed the production of homozygous *Tead3^F/F^* mice at the expected Mendelian ratio. Homozygous *Tead3^F/F^* mice were viable and fertile and exhibited a normal lifespan, with no obvious phenotypic abnormalities observed (data not shown).

### Validation of Cre-mediated deletion of *Tead3 in vivo*

To validate Cre-mediated excision of the conditional *Tead3* allele *in vivo*, we crossed *Tead3^F/+^* mice with germline CMV-Cre mice ^21^, which express Cre recombinase in all cells, including the germ cells, thereby enabling global deletion of loxP-flanked DNA sequences (**Figure 3A**). The resulting heterozygous *Tead3^+/−^* mice were intercrossed to generate *Tead3*^-/-^ (knock-out, KO) mice (**Figure 3A**). Genotyping and Sanger sequencing of the PCR products confirmed Cre-mediated deletion of floxed exon 3 of the *Tead3* gene at the genomic DNA level in tail tissue from adult KO mice (**Figure 3B** and **Supplemental Figure S5**). Using primers designed to detect transcripts containing the excised exon 3 region, quantitative reverse transcription PCR (qRT-PCR) and Sanger sequencing of the resulting qRT-PCR products, confirmed the absence of detectable exon 3-containing *Tead3* transcripts in aortas from adult KO mice (**Figure 3C-E** and **Supplemental Figure 5A-B**). As designed by EUCOMM, deletion of exon 3 disrupts the reading frame between exons 2 and 4, resulting in a frameshift and the introduction of a premature termination codon, ultimately leading to loss of TEAD3 expression (**Supplemental Figure S6B**). Despite extensive testing of commercially available antibodies, we were unable to verify endogenous TEAD3 protein in adult mouse aortic tissue by Western blotting or immunostaining. Unexpectedly, *Tead3*^-/-^ mice remained viable for at least one year and were fertile. They also appeared normal, with no gross physical or behavioral abnormalities observed (data not shown).

**Figure 3.**
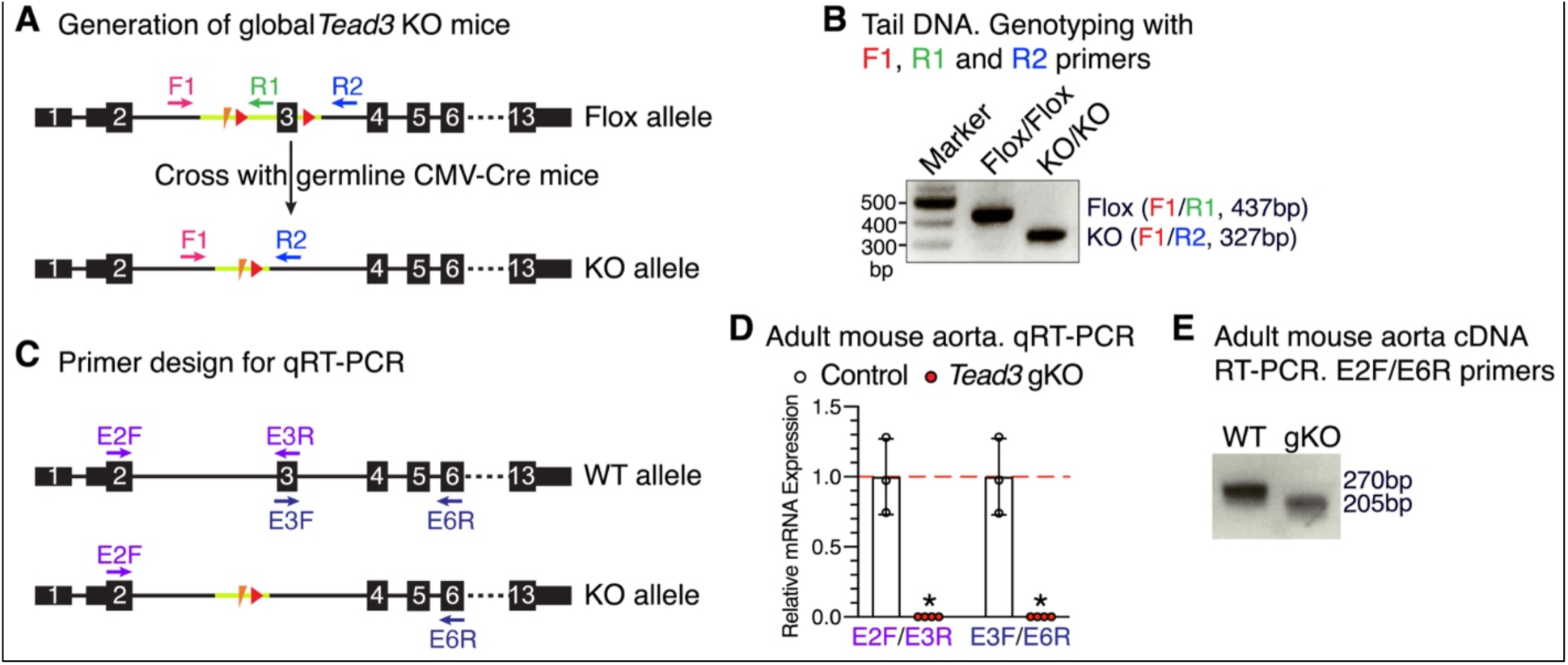
Generation of global *Tead3* knockout (gKO) mice. **A.** Schematic representation of the strategy used to generate global *Tead3* KO mice by crossing *Tead3* floxed mice with mice expressing germline Cre recombinase under the control of the CMV promoter (CMV-Cre). Cre-mediated recombination between the loxP sites flanking E3 generated the *Tead3* null/KO allele. **B.** Representative agarose gel electrophoresis images showing PCR-based genotyping of the floxed and KO alleles using tail genomic DNA isolated from adult floxed and gKO mice. The F1, R1, and R2 primers used for genotyping are indicated in “**A**”. **C.** Schematic representation of the primer design used to examine *Tead3* mRNA expression between WT and KO mice. **D.** Quantitative RT-PCR (qRT-PCR) analysis of *Tead3* mRNA expression in aortic tissues isolated from adult mice generated by intercrossing *Tead3* heterozygous mice, using the primer sets shown in “**C**”. *p<0.05, compared to Control. **E.** Representative agarose gel electrophoresis image showing PCR amplification of *Tead3* cDNA from aortic tissues of adult control and gKO mice using the E2F/E6R primer pair. The resulting PCR products were purified and subjected to Sanger sequencing to validate the deletion of *Tead3* E3, as shown in **Supplemental Figure S6**.

In summary, we generated a conditional *Tead3* mouse model and validated Cre-mediated deletion of exon 3 *in vivo*.

## Discussion

The four mammalian TEAD paralogs have overlapping expression patterns and share the capacity to mediate YAP/TAZ-dependent transcription ^3^. Their relative abundance varies across tissues, cell types, and developmental stages. In mice, *Tead2* and *Tead4* are the principal paralogs expressed during preimplantation development, while Tead1 and Tead2 overlap after implantation in the neural plate, notochord, and somites. Tead1 and Tead4 are also co-expressed in developing skeletal muscle, and human TEAD3 is reported to be expressed in the placenta^14,22,23^. Our expression analyses extend these observations to adult human and mouse tissues. We found *TEAD3* was the most abundant TEAD paralog transcript in all human arterial and visceral smooth muscle-rich tissues examined, whereas TEAD4 transcripts were barely detectable in those samples. In mice, *Tead1* predominated across all three types of muscle tissues in addition to lung and kidney as profiled by FANTOM5 CAGE, whereas *Tead3* was prominently expressed in the aorta and bladder. *T*e*ad2* and *Tead4* exhibit generally low expression across most adult mouse tissues. Cardiac single-nucleus RNA-seq profiles further resolved this overlapping expression at the cellular level. In both adult human and mouse hearts, TEAD1/*Tead1* was broadly detected, with the highest expression in CMs, but was undetectable in macrophages. The predominant expression of *Tead1* in postnatal mouse cardiomyocytes may help explain the acute lethality following cardiomyocyte-specific *Tead1* ablation, as previously reported ^17,24^. TEAD2/*Tead2* expression was generally weak but was also detectable at low levels in ECs and fibroblasts. TEAD3/*Tead3* expression was evident in human and mouse cardiac fibroblasts, CMs, SMCs, and pericytes, but not in ECs. In contrast, TEAD4/*Tead4* expression was weakly detected in ECs. Based on the overlapping expression of *Tead1* and *Tead3* in adult mouse and human hearts, we speculate that TEAD1 and TEAD3 may have compensatory roles in CMs, SMCs, pericytes, and fibroblasts in the heart.

An important limitation of this transcriptional analysis is that the expression of all four TEAD TFs was assessed exclusively at the mRNA level. Future studies are needed to characterize their protein expression and cellular distribution by immunostaining using isoform-specific antibodies. However, the availability of highly specific and reliable antibodies against individual TEAD family members remains a significant challenge. Endogenous epitope tagging of individual *Tead* genes represents a promising alternative approach to overcome this limitation and enable the specific detection and characterization of each TEAD protein.

To our surprise, global *Tead3* knockout mice did not exhibit an overt phenotype under baseline conditions. This finding may indicate that *Tead3* is dispensable for normal mouse development; however, it also raises the possibility that other TEAD family members compensate for the loss of TEAD3. The latter hypothesis is supported by the overlapping expression patterns of TEAD family members, their shared ability to recognize the consensus MCAT DNA-binding element, and emerging evidence that TEAD TFs exhibit both distinct and redundant functions. For example, knockdown studies have shown that TEAD1 and TEAD3 redundantly regulate human epidermal proliferation ^25^. In primary myoblast, individual knockdown of *Tead1*, *Tead2*, or *Tead4* had little effect on differentiation, whereas simultaneous knockdown of *Tead1* and *Tead4* or of all three paralogs strongly impaired it ^18^. In the endothelium, compound deletion of *Tead1*, *Tead2* and *Tead4* produced a sparse, hypocellular retinal network with fewer proliferating endothelial cells, whereas inactivating individual TEADs had only a minor effect ^26^. These phenotypic findings are consistent with the overlapping expression patterns of *Tead1*, *Tead2*, and *Tead4* in ECs in the mouse heart. Therefore, the *Tead3* floxed mouse line generated in this study provides a valuable genetic tool for investigating potential functional redundancy between TEAD3 and other TEAD family members and for defining their distinct and overlapping roles in tissue development, homeostasis, and disease.

Although global ablation of *Tead3* does not result in an overt phenotype in mice, *Tead3* deficiency may exacerbate or attenuate organ damage and alter cellular responses under pathological conditions. Consistent with this notion, smooth muscle-specific deletion of *Tead1* does not produce an overt phenotype under baseline conditions, whereas neointimal formation following vascular injury is significantly reduced in these mice ^27^. Similarly, *Tead4* skeletal muscle-specific KO mice exhibit no apparent abnormalities in muscle fiber size, muscle mass, or grip strength, potentially due to functional compensation by TEAD1. However, following potent myotoxic reagent notexin-induced muscle injury, *Tead4* inactivation delays normal muscle regeneration ^18^. These findings suggest that, despite the general concept of functional redundancy among TEAD family members, their contributions may differ depending on the cellular context and physiological or pathological conditions. Future studies are warranted to investigate the functional consequences of *Tead3* deficiency under pathological conditions.

In summary, we anticipate that the *Tead3^F/F^* mice generated in this study, when combined with conditional alleles of other *Tead* family members, especially with *Tead1*, will enable investigations into functional redundancy among TEAD transcription factors in specific cell types using cell type-specific Cre drivers, thereby advancing our understanding of the roles and underlying mechanisms of TEADs across diverse tissues in physiological and pathological processes.

## Methods

### Generation of the *Tead3* conditional allele in mouse

The *Tead3* mouse strain C57BL/6N-A^tm1Brd^ *Tead3*^tm1a(EUCOMM)Wtsi^/WtsiH used in this study was generated from the ES cell clone EPD0453_5_B05 produced by the EUCOMM program ^19,20^. Briefly, the *Tead3* gene-targeting vector PG00102_X_8_C12 was constructed with two homologous arms: a 5’ arm of 5,638 bp containing *Tead3* exon 2 and portions of introns 1 and 2, and a 3’ arm of 3,405 bp containing downstream sequences of *Tead3* exons 3 and 4. The targeting construct also carried the L1L2_Bact_P cassette, which included an FRT site followed by the En2 splice acceptor (SA)/*LacZ*/neomycin (*neo*) cassette under the control of the human β-actin promoter. The first loxP site was inserted between the En2 SA/*LacZ* and *neo* cassettes. A second FRT site and a second loxP site were inserted upstream of *Tead3* exon 3, while a third loxP site was inserted downstream of exon 3. Thus, *Tead3* exon 3 is flanked by two loxP sites, allowing its conditional deletion following Cre-mediated recombination.

The targeting vector was introduced into C57BL/6N-derived JM8A3.N1 ES cells by electroporation. Correct homologous recombination in positive ES cell clones was confirmed by long-range PCR. The targeted ES cell clone EPD0453_5_B05 was used to generate chimeric mice by injection into C57BL/6 host blastocysts. The resulting chimeric mice were bred with wild-type C57BL/6 mice to obtain germline transmission of the targeted allele, generating *Tead3^LacZ/+^* mice at the Wellcome Trust Sanger Institute-MRC Harwell. The resulting mice were subsequently transferred to Augusta University and then to LSU Health Shreveport (LSUHS).

*Tead3* floxed mice were obtained by mating female *Tead3^LacZ/+^* mice were crossed with male FLP deleter mice (Jackson Laboratory, stock #: 009086) ^28^ to excise the En2 SA/*LacZ/neo* cassette. Mice carrying the resulting *Tead3* floxed (F) allele were identified by genotyping and bred to establish a homozygous *Tead3^F/F^* line maintained on a C57BL/6J genetic background. The *Tead3^LacZ/+^* mice described in this study are available to the research community through EUCOMM. The *Tead3* floxed mice generated in this study will be available upon request. All animal experiments were approved by the Institutional Animal Care and Use Committees (IACUCs) of Augusta University and LSUHS.

### Generation of *Tead3* global KO mouse

*Tead3^F/+^* female mice were bred with male mice ubiquitously expressing Cre (CMV-Cre, Jackson lab, stock #: 006054) ^21^ that is under the transcriptional control of a human cytomegalovirus minimal promoter to delete loxP-flanked exon 3 of the *Tead3* gene in all tissues, including germ cells. The resultant *Tead3^+/-^* heterozygous mice were subsequently intercrossed to yield mice with a global deletion of *Tead3* (*Tead3^-/-^*).

### DNA extraction, genotyping by PCR (Polymerase Chain Reaction) and Sanger sequencing

Genomic DNA was prepared from tail biopsies essentially following the manufacturer’s instructions (Viagen Biotech. Catalog #: 301-C), and genotypes were determined by PCR by using the primers listed in **Supplemental Table 1A**. PCR products were then run on agarose gel and visualized under UV after stained with ethidium bromide. In some cases, PCR product band after separated in agarose gel was purified by an agarose gel extraction kit (Thermo Scientific™ GeneJET Gel Extraction Kit. Catalog #: FERK0692) for Sanger sequencing. All sequencing was performed by Genewiz (https://www.genewiz.com/public/services/sanger-sequencing).

### Total RNA isolation and quantitative reverse transcription PCR (qRT-PCR)

Total RNA from adult mouse aortas was extracted by TRIzol reagent (Invitrogen. Catalog #: 15596026). 800 ng of RNA was utilized as a template for RT with random hexamer primers using the High-Capacity RNA-to-cDNA Kit (Invitrogen. Catalog #: 4387406). qRT-PCR was performed with respective gene-specific primers in **Supplemental Table 1B**. All samples were amplified in duplicate with minimal three biological duplicates. Relative gene expression was converted using the 2^-△△ct^ method against the internal control glyceraldehyde-3-phosphate dehydrogenase (*Gapdh*) for mouse as we previously published ^7,8,29^. PCR products generated from cDNA derived from adult control and *Tead3* gKO mouse aortas using the E2F and E6R primer set were separated by agarose gel electrophoresis and subsequently subjected to Sanger sequencing.

### Analysis of public transcriptomic datasets

Human *TEAD1-4* expression data were obtained from GTEx (v11) as gene-level transcripts per million (TPM) values using all samples that passed GTEx quality control. Mouse FANTOM5 CAGE counts were aggregated at the gene level, trimmed mean of M-values (TMM)-normalized, and converted to counts per million (CPM) using edgeR. snRNA-seq count matrices from four publicly available datasets (SCP1303, Broad Single Cell Portal ^30^; GSE263648 ^31^; GSE128628 ^32^; and GSE214611 ^33^) were processed using Seurat, as previously described ^34^. The SCP1303 dataset included only 16 control hearts for analysis. Ambient RNA contamination was corrected using decontX, and low-quality nuclei were excluded based on gene counts and mitochondrial read fractions. The retained nuclei were log-normalized and clustered, and cell types were manually annotated based on canonical cell-type markers and module scores.

### Statistical analysis

Data are expressed as means ± SE. Group comparisons were made by unpaired Student’s t test in Prism software (GraphPad). P values below 0.05 were taken as the threshold for statistical significance.

## Author Contributions

Study design: Jiliang Zhou and Xiaohui Guan. Data collection: Xiaohui Guan, Min Hu, Xiangqin He, Juanjuan Zhao, Kunzhe Dong and Guoqing Hu. Data interpretation: Jiliang Zhou and Xiaohui Guan. Manuscript writing: Xiaohui Guan and Jiliang Zhou. Funding acquisition: Jiliang Zhou. All the authors have read and agreed to the final version of the manuscript.

## Acknowledgements

We thank the Wellcome Trust Sanger Institute Mouse Genetics Project (Sanger MGP) and its funders for providing the mutant mouse line C57BL/6N-A^tm1Brd^ *Tead3*^tm1a(EUCOMM)Wtsi^/WtsiH, and the European Mouse Mutant Archive (www.infrafrontier.eu) partner MRC Harwell Institute from which the mouse line was received. Funding and associated primary phenotypic information may be found at www.sanger.ac.uk/mouseportal. This study was in part supported by grants from the National Heart, Lung, and Blood Institute, NIH (R01HL179809, R01HL176881 and R01HL157568 to Jiliang Zhou). Dr. Min Hu is supported by the Victor McKusick Postdoctoral Fellowship from the Marfan Foundation and the Malcolm Feist Postdoctoral Fellowship from the Center for Cardiovascular Diseases and Sciences at LSUHS.

