## Supplemental Material for "Generation and Validation of a Conditional *Tead3* Mouse Model"

**Corresponding author:**

Dr. Jiliang Zhou: jiliang.zhou@lsuhs.edu


**This supplementary information includes:**

**A. Supplemental Table 1:** Primer information for genotyping and qRT-PCR

**B. Supplemental Figures:**

Supplemental Figure S1: Expression of *Tead* TFs in the adult mouse heart

Supplemental Figure S2: Wild-type *Tead3* allele DNA sequence

Supplemental Figure S3: *Tead3* LacZ allele DNA sequence

Supplemental Figure S4: *Tead3* floxed allele DNA sequence

Supplemental Figure S5: *Tead3* KO allele DNA sequence

Supplemental Figure S6: cDNA sequences derived from the aortas of adult wild-type and *Tead3* gKO mice.

### Supplemental Table 1. Primer information for genotyping and qRT-PCR.

**A.** Primers used for genotyping *Tead3* LacZ, floxed and KO mice. F: Forward; R: reverse

| Primer Name | Sequence (5’-3’) |
| --- | --- |
| F1 | AATGTGGCAGTTCTGGGGAGGC |
| Trap R1 | TATCGTGGTATCGTTATGCGCC |
| R1 | TTCTCTGCCCCTTCTCTGGTGA |
| R2 | GTTGCTACTCTGCCTGATCTACTGAA |
| FLP F | CACTGATATTGTAAGTAGTTTGC |
| FLP R | CTAGTGCGAAGTAGTGATCAGG |
| Cre F | GCGGTCTGGCAGTAAAAACTATC |
| Cre R | CTGATCCTGGCAATTTCGGCTATACG |

**B.** Primers used for qRT-PCR or RT-PCR. F: Forward; R: reverse

| Primer Name | Sequence (5’-3’) |
| --- | --- |
| E2F | ACATCGAGCAGAGCTTTCAGGAGGC |
| E3R | CTCAGCTTGATGTAGCGGGCAATCA |
| E3F | TGATTGCCCGCTACATCAAGCTGAG |
| E6R | ATGCCATGCTCTGGAGAGCTTTGTC |
| *Gapdh* F | GGCATTGCTCTCAATGACAA |
| *Gapdh* R | TGTGAGGGAGATGCTCAGTG |

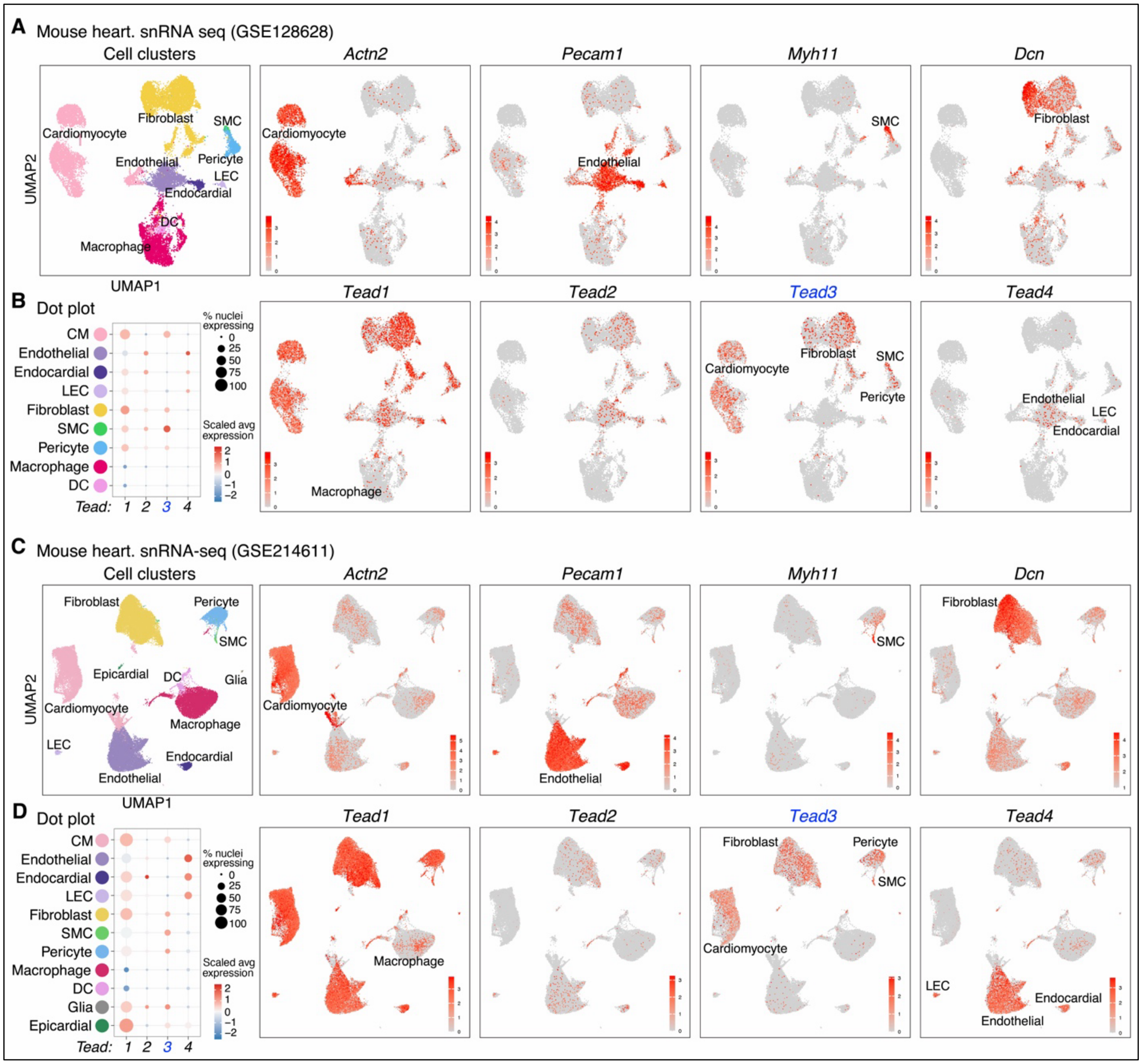


**Supplemental Figure S1. Cell type expression of *Tead1-4* in independent adult mouse heart snRNA-seq datasets.** UMAP embeddings of mouse cardiac single-nucleus RNA-seq datasets from GSE128628 (**A**) and GSE214611 (**C**). Cell clusters are color-coded according to their annotations. Feature plots show the expression of the indicated cell-type markers and *Tead* paralog transcripts. Dot plots are further used to demonstrate *Tead* gene expression across different cell types in the adult mouse heart (**B** and **D**). CM, cardiomyocyte. EC, endothelial cell. LEC, lymphatic endothelial cells. SMC, smooth muscle cell. DC, dendritic cell.

***Tead3* wildtype allele DNA sequence (F1 and R2, 886bp; F1 and R1, 286bp)**

```
F1                 20                    40                    60                    80
AATGTGGCAG TTCTGGGGAG GCCAAGAGGT TGGGGGGCTG AGCACACACC CTGGATGCTG ACATACACCC TGTGGTATGT

                  100                   120  Replaced by FRT and loxP sequence (67bp) 160
CTAGGCGGCC CCCACATTGT ATAGCCTACT CCCCAAGATG GTCTCTGGTG TTGTGCAGAG TCCCTACCCC CAGACCCAGA

                  180                   200                   220                   240
GAGGATTGGG CAATGCCATA GGGGTCACTG GCACAAGGAC CCAGGGATAG ACCTTAACAC AAGCTGTCAG TATAAGAGAC

                  260                   280     R1            300                   320
ATATCAGAGG TCTCCTGTCT TCCTTCACCA GAGAAGGGGC AGAGAACTTA TTCCGGGTCC CCCATGATCA GGATGAAGCT

                  340                   360                   380                   400
AGACAGAACA GCTTACAGAT AGAGGATGTG GGCTGAGACC TATCCAAACC CTCAGCCTCT GAGCCTTGCT GCCCAGGAAG

                  420                   440                   460                   480
CCTGTCAAGG CTTTTTCTGT AGGCTATGCC TTCCACCAAG TCCTGGAGGC AGTGATGAGG AGCCCTGAGT AGGTGTGCCC

                  500                   520                   540            Exon 3 560
AGGCACCCGC CCCCCCACCC CCGGGTTCTA CCCTCTCCCT CAGTCCTCAC CGGCTCTGTC TCCCTGACTA GGTCGAAATG

                  580                   600                   620                   640
AGCTGATTGC CCGCTACATC AAGCTGAGGA CTGGAAAAAC CAGGACAAGA AAACAGGTAG AGAGATGGCT CTGGTCCCCT

                  660                   680                   700                   720
GTCACACCAC CAGTGGATAC CTTGATGGAT ACCTTGGATG TAGGAAGCAC AGTTTAGCTC ACAGGGCCTG TTCATCAGTC

                  740                   760                   780                   800
AGAAAGATGG GTATTTGGCT AGTTGGGCTG GGTAGTAAAA CAGCCACAGT CCTGCTGGAG GTTGGCCTGG AGGAAGGATG

                  820        Replaced by LoxP sequence (29bp) 860                   880
TCAGAACCTC CTTTGGAAGG TGTGGGAGTT AACCAGGGAG GGACCATGCC AAGTGGGGAG TTCAGTAGAT CAGGCAGAGT
    R2
AGCAAC
```

**Supplemental Figure S2. DNA sequence of the wild-type *Tead3* allele.** The primer sequences used for genotyping are highlighted in different colors. The targeted exon 3 is boxed in brown. F, forward primer; R, reverse primer.

***Tead3* lacZ allele DNA sequence (F1 and Trap R1, 150bp)**

```
F1                 20                    40                    60                    80
AATGTGGCAG TTCTGGGGAG GCCAAGAGGT TGGGGGGCTG AGCACACACC CTGGATGCTG ACATACACCC TGTGGTATGT

                  100                   120                   140    Trap R1        160
CTAGGCGGCC CCCACATTGT ATAGCCTACT CCCCAAGATG GTCTCTAAGG CGCATAACGA TACCACGATA TCAACAAGTT

                  180                   200     FRT           220                   240
TGTACAAAAA AGCAGGCTGG CGCCGGAACC GAAGTTCCTA TTCCGAAGTT CCTATTCTCT AGAAAGTATA GGAACTTCGA

                  260                   280                   300                   320
ACCCTTTCCC ACACCACCCT CCACACTTGC CCCAAACACT GCCAACTATG TAGGAGGAAG GGGTTGGGAC TAACAGAAGA

                  340                   360                   380                   400
ACCCGTTGTG GGGAAGCTGT TGGGAGGGTC ACTTTATGTT CTTGCCCAAG GTCAGTTGGG TGGCCTGCTT CTGATGAGGT

                  420                   440                   460                   480
GGTCCCAAGG TCTGGGGTAG AAGGTGAGAG GGACAGGCCA CCAAGGTCAG CCCCCCCCCC CTATCCCATA GGAGCCAGGT

                  500                   520                   540                   560
CCCTCTCCTG GACAGGAAGA CTGAAGGGGA GATGCCAGAG ACTCAGTGAA GCCTGGGGTA CCCTATTGGA GTCCTTCAAG

                  580                   600                   620                   640
GAAACAAACT TGGCCTCACC AGGCCTCAGC CTTGGCTCCT CCTGGGAACT CTACTGCCCT TGGGATCCCC TTGTAGTTGT

                  660                   680                   700                   720
GGGTTACATA GGAAGGGGGA CGGGATTCCC CTTGACTGGC TAGCCTACTC TTTTCTTCAG TCTTCTCCAT CTCCTCTCAC

                  740                   760                   780                   800
CTGTCTCTCG ACCCTTTCCC TAGGATAGAC TTGGAAAAAG ATAAGGGGAG AAAACAAATG CAAACGAGGC CAGAAAGATT

                  820                   840                   860                   880
TTGGCTGGGC ATTCCTTCCG CTAGCTTTTA TTGGGATCCC CTAGTTTGTG ATAGGCCTTT TAGCTACATC TGCCAATCCA

                  900                   920                   940                   960
TCTCATTTTC ACACACACAC ACACCACTTT CCTTCTGGTC AGTGGGCACA TGTCCAGCCT CAAGTTTATA TCACCACCCC

                  980                  1000                  1020                  1040
CAATGCCCAA CACTTGTATG GCCTTGGGCG GGTCATCCCC CCCCCCACCC CCAGTATCTG CAACCTCAAG CTAGCTTGGG

                 1060                  1080                  1100 Splicing acceptor 1120
TGCGTTGGTT GTGGATAAGT AGCTAGACTC CAGCAACCAG TAACCTCTGC CCTTTCTCCT CCATGACAAC CAGGTCCCAG

                 1140                  1160                  1180                  1200
GTCCCGAAAA CCAAAGAAGA AGAACCCTAA CAAAGAGGAC AAGCGGCCTC GCACAGCCTT CACTGCTGAG CAGCTCCAGA

                 1220                  1240   Mouse En2 exon 1260                  1280
GGCTCAAGGC TGAGTTTCAG ACCAACAGGT ACCTGACAGA GCAGCGGCGC CAGAGTCTGG CACAGGAGCT CGGTACCCGG

                 1300                  1320                  1340                  1360
AAGATCTGGA CTCTAGAGAA TTCCGCCCCT CTCCCTCCCC CCCCCCTAAC GTTACTGGCC GAAGCCGCTT GGAATAAGGC

                 1380                  1400                  1420                  1440
CGGTGTGCGT TTGTCTATAT GTTATTTTCC ACCATATTGC CGTCTTTTGG CAATGTGAGG GCCCGGAAAC CTGGCCCTGT

                 1460                  1480                 IRES                     →
CTTCTTGACG AGCATTCCTA GGGGTCTTTC CCCTCTCGCC AAAGGAATGC AAGGTCTGTT GAATGTCGTG AAGGAAGCAG
```

**Supplemental Figure S3. Partial DNA sequence of the *Tead3* LacZ allele.** The primer sequences used for genotyping are highlighted in red (F1) and purple (Trap R1), respectively. F, forward primer; R, reverse primer. IRES: Internal Ribosome Entry Site.

***Tead3* flox allele DNA sequence (F1 and R2, 1088bp; F1 and R1, 437bp)**

```
F1                 20                    40                    60                    80
AATGTGGCAG TTCTGGGGAG GCCAAGAGGT TGGGGGGCTG AGCACACACC CTGGATGCTG ACATACACCC TGTGGTATGT

                  100                   120                   140                   160
CTAGGCGGCC CCCACATTGT ATAGCCTACT CCCCAAGATG GTCTCTAAGG CGCATAACGA TACCACGATA TCAACAAGTT

                  180                   200     FRT           220                   240
TGTACAAAAA AGCAGGCTGG CGCCGGAACC GAAGTTCCTA TTCCGAAGTT CCTATTCTCT AGAAAGTATA GGAACTTCGT

    LoxP          260                   280                   300                   320
CGAGATAACT TCGTATAGCA TACATTATAC GAAGTTATGT CGAGATATCT AGACCCAGCT TTCTTGTACA AAGTGGTTGA

                  340                   360                   380                   400
TATCTCTATA GTCGCAGTAG GCGGCAAGGA CCCAGGGATA GACCTTAACA CAAGCTGTCA GTATAAGAGA CATATCAGAG

                  420                R1 440                   460                   480
GTCTCCTGTC TTCCTTCACC AGAGAAGGGG CAGAGAACTT ATTCCGGGTC CCCCATGATC AGGATGAAGC TAGACAGAAC

                  500                   520                   540                   560
AGCTTACAGA TAGAGGATGT GGGCTGAGAC CTATCCAAAC CCTCAGCCTC TGAGCCTTGC TGCCCAGGAA GCCTGTCAAG

                  580                   600                   620                   640
GCTTTTTCTG TAGGCTATGC CTTCCACCAA GTCCTGGAGG CAGTGATGAG GAGCCCTGAG TAGGTGTGCC CAGGCACCCG

                  660                   680                   700  Exon 3           720
CCCCCCCACC CCCGGGTTCT ACCCTCTCCC TCAGTCCTCA CCGGCTCTGT CTCCCTGACT AGGTCGAAAT GAGCTGATTG

                  740                   760                   780                   800
CCCGCTACAT CAAGCTGAGG ACTGGAAAAA CCAGGACAAG AAAACAGGTA GAGAGATGGC TCTGGTCCCC TGTCACACCA

                  820                   840                   860                   880
CCAGTGGATA CCTTGATGGA TACCTTGGAT GTAGGAAGCA CAGTTTAGCT CACAGGGCCT GTTCATCAGT CAGAAAGATG

                  900                   920                   940                   960
GGTATTTGGC TAGTTGGGCT GGGTAGTAAA ACAGCCACAG TCCTGCTGGA GGTTGGCCTG GAGGAAGGAT GTCAGAACCT

                  980                  1000      LoxP        1020                  1040
CCTTTGGAAG GTGTGGGAGT TAGAGATGGC GCAACGCAAT TAATGATAAC TTCGTATAGC ATACATTATA CGAAGTTATG

                 1060                  1080       R2
GTCTGAGCTC GCCATCAGTT CATTCAGTAG ATCAGGCAGA GTAGCAAC
```

**Supplemental Figure S4. DNA sequence of the *Tead3* floxed allele.** The primer sequences used for genotyping are highlighted in red (F1), green (R1), and blue (R2). F, forward primer; R, reverse primer. The exon 3 sequence is boxed in brown.

***Tead3* KO allele DNA sequence (F1 and R2, 327bp)**

```
F1                 20                    40                    60                    80
AATGTGGCAG TTCTGGGGAG GCCAAGAGGT TGGGGGGCTG AGCACACACC CTGGATGCTG ACATACACCC TGTGGTATGT

                  100                   120                   140                   160
CTAGGCGGCC CCCACATTGT ATAGCCTACT CCCCAAGATG GTCTCTAAGG CGCATAACGA TACCACGATA TCAACAAGTT

                  180                   200     FRT           220                   240
TGTACAAAAA AGCAGGCTGG CGCCGGAACC GAAGTTCCTA TTCCGAAGTT CCTATTCTCT AGAAAGTATA GGAACTTCGT

    LoxP          260                   280                   300                   320
CGAGATAACT TCGTATAGCA TACATTATAC GAAGTTATGG TCTGAGCTCG CCATCAGTTC ATTCAGTAGA TCAGGCAGAG

     R2
TAGCAAC
```

**Supplemental Figure S5. DNA sequence of the *Tead3* KO allele.** The primer sequences used for genotyping are highlighted in red (F1) and blue (R2). F, forward primer; R, reverse primer.

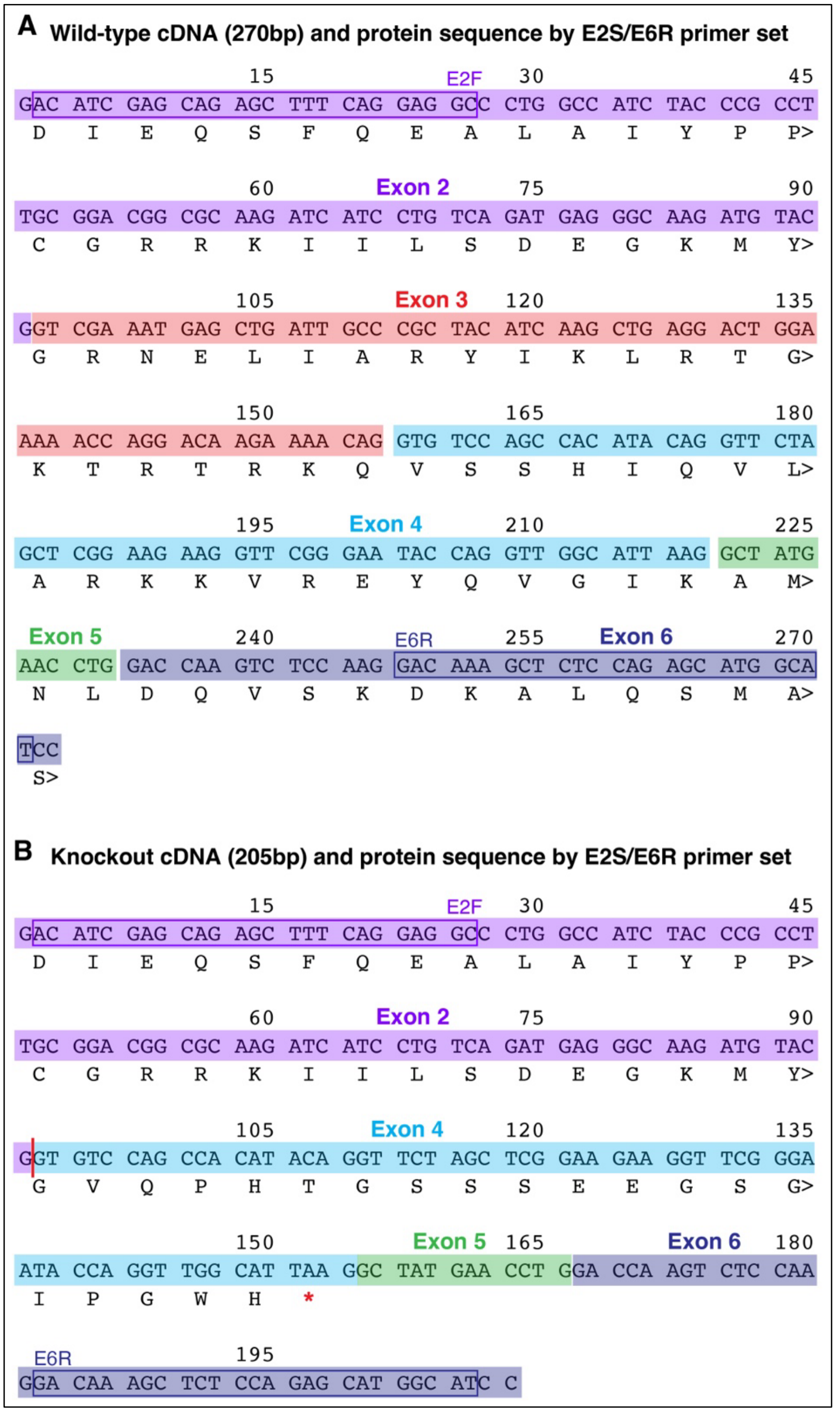


**Supplemental Figure S6. cDNA sequences derived from the aortas of adult wild-type (A) and *Tead3* gKO (B) mice using the E2F/E6R primer set.** The primer sequences used for RT-PCR are boxed in purple (E2F) and dark blue (E6R). All exons are shaded in difference colors. The translated protein sequence is shown below the corresponding cDNA sequence. In “**B**” the asterisk (*) indicates a premature stop codon, and the red bar indicates the junction between exons 2 and 4 after deletion of exon 3.
